# Validated Axenic Rearing System for Black Soldier Fly Reveals Substrate-Dependent Microbial Contributions to Larval Nutrition

**DOI:** 10.64898/2026.12.11.773257

**Authors:** Nathaniel A. Sibinga, Daniele Bruno, Jill Anthonissen, Martina Marzari, Gianluca Tettamanti, Jeroen De Smet

## Abstract

The microbiome of black soldier fly (BSF, *Hermetia illucens*) larvae is thought to contribute to nutrient acquisition and substrate degradation. We report a validated protocol for axenic rearing from egg to adult to facilitate explicit tests of microbiome function. Sterility was demonstrated using complementary approaches: culture-based, PCR-based, and transmission electron microscopy. Sterilized eggs progressed through larval, pupal, and adult stages, indicating that germ-free development is viable and positioning BSF as a tractable gnotobiotic model. Germ-free larval performance was compared on two common lab diets: chicken feed and wheat bran. While axenic larvae grew on sterilized chicken feed, sterilized wheat bran failed to support growth. However, pre-incubation of moistened wheat bran for 3 days prior to sterilization rescued growth, showing that the benefits conferred by the environmental microbiome persist even after sterilization. This result illustrates that microbial interactions with the substrate, rather than the host directly, can drive substrate nutritional quality.

## Introduction

The black soldier fly (BSF, *Hermetia illucens*) lays its eggs on decomposing organic matter, after which the larvae emerge to feed and grow at a prodigious rate – increasing their mass 10,000-fold in as little as two weeks under optimal conditions. Their remarkable growth rate and adaptability to a wide range of substrates have led to the emergence of BSF larvae (BSFL) as a cornerstone species for sustainable bioconversion, efficiently transforming low-value organic residues into biomass for feed and other applications^1^. Mounting evidence indicates that gut-associated microbes contribute to digestion, pathogen suppression, and host performance, yet taxonomic “core” membership appears substrate-dependent and ecologically plastic^2,3^. However, BSFL develop embedded inside of microbe-rich three-dimensional matrices, and the significance of environmental microbiome functions for BSFL has likely been under-studied thus far^4,5^. These features make *H. illucens* a compelling model for probing microbe–substrate–host interactions, but also complicate efforts to standardize biology across facilities and substrates.

Despite rapid growth of the field, most inferences about microbial function in BSFL have been drawn from correlations between microbiome composition and performance, or from post hoc substrate–microbiome associations along the gut^4^. Germ-free (axenic) or gnotobiotic models offer a more direct route to resolving microbial contributions and several groups have begun to develop such systems for *H. illucens*^6–12^. However, a consensus method has yet to emerge: reported outcomes range from negligible larval growth to apparently normal development, and studies differ considerably in the extent to which sterility is validated and growth trajectories are benchmarked against conventionally reared controls. Where axenic larvae fail to thrive, it can be difficult to determine whether the observed phenotypes reflect genuine dependence on microbial symbionts or artefacts of the axenization protocol itself – for example, nutrient-degradation in autoclaved diets^6^. Conversely, where growth is reported, limited methodological detail can make it challenging for other laboratories to reproduce or build on these results. Without a developmentally competent axenic baseline supported by rigorous sterility validation, it remains difficult to attribute specific functional roles to the microbiome or to standardize gnotobiotic interventions across BSF facilities. Reviews of the field have echoed this need for reproducible methods and functional assays that move beyond description^13,14^.

A challenge that has received comparatively little attention is that an “axenic BSFL model” likely depends as much on the germ-free condition of the substrate as the germ-free condition of the larvae themselves^5^. BSFL have evolved to thrive in the presence of host and environmental microbiomes, and the two microbial communities have been shown to be linked to one another^15^. Reproducing the physical and nutritional conditions of the substrate environment in the absence of viable microbes is a challenge that has thus far largely been overlooked in BSFL. In related saprophagous Diptera species, especially houseflies (*Musca domestica*), the importance of microbe-mediated substrate conditioning has long been recognized^16,17^. These patterns suggest that the presence (or prior activity) of microbes in the substrate can be a determinant of dietary value, yet direct tests of this principle in BSF and other production insects are limited.

Here, we establish and validate an axenic rearing method for BSF larvae that is reported in sufficient detail to be usable by the research community (open access protocol available^18^). We (i) verify axenity using complementary assays (culture-based detection, universal PCR amplification, and transmission electron microscopy analysis); (ii) benchmark growth and development of axenic larvae relative to conventional rearing; and (iii) demonstrate proof-of-principle that the platform can reveal microbe-diet-host interactions by comparing chicken feed and wheat bran substrates with distinct microbial histories (fresh, sterilized, or pre-incubated and then sterilized). This comparison reveals that microbe-dependence of BSFL growth is substrate-specific, and that a pre-incubation step to facilitate microbial growth in wheat bran prior to sterilization rescues growth. Together, these results provide a validated germ-free BSF framework for mechanistic studies of host–microbe and microbe–diet interactions, complementing ongoing efforts to characterize and exploit the functional contributions of the microbiome in this increasingly important production species.

## Materials and Methods

### Axenic rearing

Eggs were obtained from the primary BSF colony maintained by the Centre of Expertise Sustainable Biomass (Thomas More University of Applied Sciences, Geel, Belgium). For the transmission electron microscopy (TEM) experiments, eggs were obtained from the colony maintained at University of Insubria (Varese, Italy). Egg collection traps were removed within three days and collected eggs were incubated overnight (ambient conditions: 27 °C, 65% relative humidity (RH)) and subsequently inspected under the microscope to ensure the absence of newly-hatched first instar larvae. Clutches with visible embryonic antennal spots – indicative of advanced embryonic development^19^ – were selected for sterilization. Sterilization was performed in plastic tubes (1.5 mL) with approximately 20mg of eggs, with all steps conducted in a biosafety cabinet (EuroFlow Type EF/S, Baker EMEA, the Netherlands). As reported in Figure 1, eggs received three cycles of alternating washes with 70% ethanol and 0.6% sodium hypochlorite (1 mL), followed by three washes with sterile distilled water. Using a wide orifice pipette tip, eggs were gently resuspended in sterile water and transferred to sterile filter paper to dry in a biosafety cabinet until visibly dry (typically 30–45 minutes, though drying times will vary with airflow rate and ambient humidity; see open access protocol^18^). For routine production of axenic larvae, the filter paper and eggs were transferred with sterile forceps to a 380 mL wide-mouth glass jar with autoclavable polypropylene lid (Lab Associates BV, the Netherlands) containing sterile chicken feed (Chicken Start Mash 259, AVEVE, Belgium). Sterile chicken feed was produced by hydrating to the maximum water holding capacity^20^ (20 g dry feed and 30 g water) and autoclaving at 121 °C for 20 minutes. Sealed glass jars with sterilized eggs were incubated at 27 °C, 65% RH.

**Figure 1:**
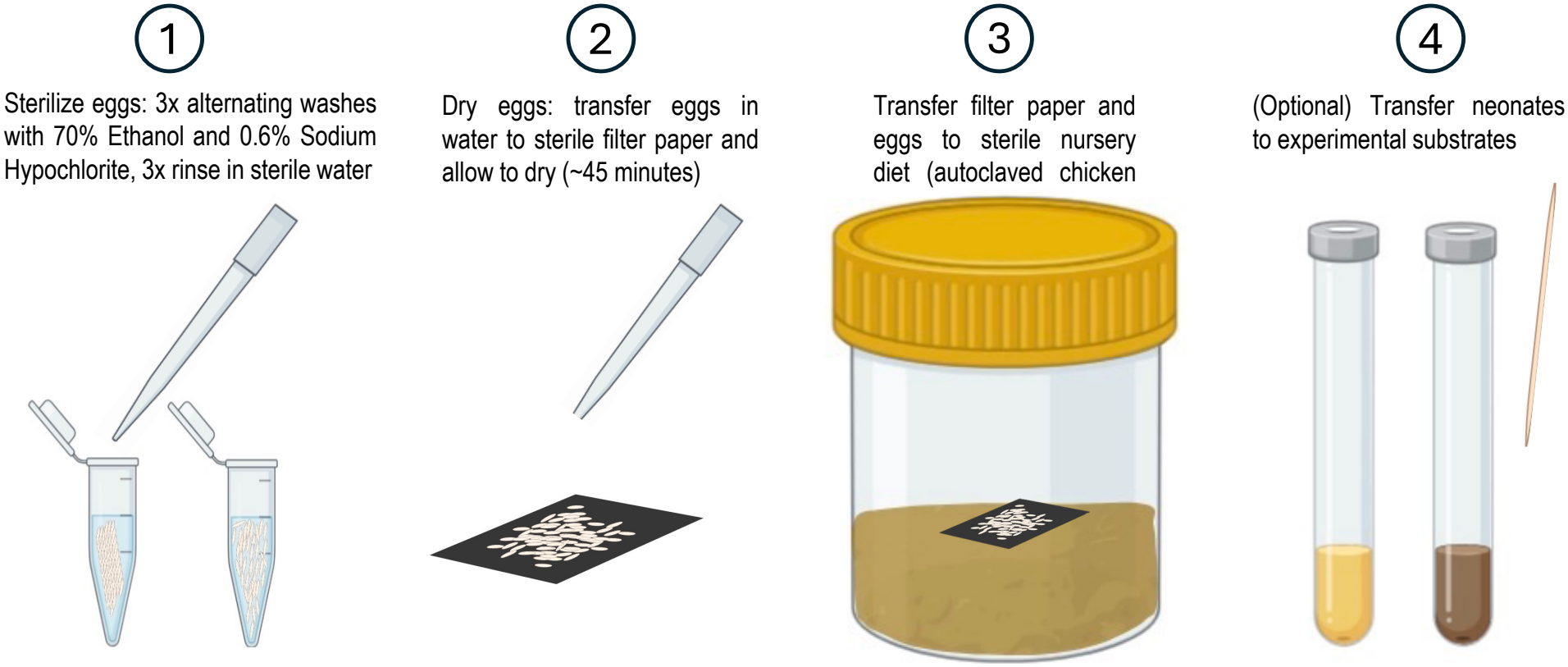
Protocol for production and rearing of axenic BSF larvae. All steps are performed in a biosafety cabinet to reduce the risk of environmental contamination. Eggs are sterilized via alternating wash steps in 70% ethanol and 0.6% sodium hypochlorite and then rinsed three times in sterile water. The suspended eggs are then transferred to sterile filter paper and allowed to dry under laminar flow before being transferred to a sterile nursery diet.

Hatch rate and sterility of treated eggs were assessed by transferring eggs with a sterile toothpick to a 1.5% agar plate with rich microbiological media (plate count agar, VWR International, Belgium) in a grid pattern. The plate was then sealed with parafilm, incubated at 27 °C, and examined twice daily under a microscope for three days. The absence of visible microbial growth confirmed sterility, while the emergence of neonate larvae was counted to determine hatch rate.

### Growth comparison

Eggs collected on the same day were used for the growth comparison between conventional and axenic larvae. Conventional rearing followed standard protocols at the Centre of Expertise Sustainable Biomass^21^. Briefly, 1 g of eggs in a plastic weighing boat were placed on 100 g of moistened chicken feed (40 g dry feed and 60 g water) in an open container and incubated for seven days (27 °C, 65% RH) before transferring to an open crate containing chicken feed (3300 g) in the same incubation chamber. Sampling of conventional larvae was conducted beginning on day 6 after egg collection and ending on day 13. Four subsamples of larvae were collected as a single scoop from different areas of the rearing container with a clean spoon and then all larvae present in each subsample were cleaned, dried, counted, and batch weighed.

Axenic rearing was prepared as described in the section above, with the following modification: using a sterile toothpick and working in a biosafety cabinet, 15 sterilized eggs were transferred from the filter paper directly to each of 36 replicate plastic vials (25 mL) containing autoclaved moistened chicken feed (5 g dry feed and 7.5 g water). Vials were closed and incubated at 27 °C, 65% RH. Each vial was numbered, and sampling order was randomized at the start of the experiment. Beginning on day 8 after egg collection, four vials were sacrificed at each timepoint for determination of larval mass. Two larvae from each vial were collected under sterile conditions for confirmation of axenic status: one each for culture-based and polymerase chain reaction (PCR) detection. The remaining larvae were cleaned, dried, counted, and weighed. For timepoints at which average larval mass remained below 20 mg only pooled larval masses were collected, while at later timepoints individual masses were determined.

Three additional control treatments using non-sterilized eggs from the same collection date were monitored: conventional (non-sterilized eggs on non-sterilized chicken feed) at 25 mL vial scale, as well as substrate-sterilized (non-sterilized eggs on autoclaved chicken feed) at both 25 mL vial and 100 g conventional nursery stage scale.

### Verification of sterility

To validate the method and ensure the absence of microbial contamination, three complementary detection methods were employed.

For the culture-based detection method, single larvae were removed from their substrate using autoclaved forceps and transferred directly to a glass vial containing 9 mL of Luria-Bertani (LB) broth (10 g/L tryptone (VWR International, Belgium), 5 g/L yeast extract (VWR International), 10 g/L NaCl) in a biosafety cabinet. Vials were incubated on a shaking incubator (Ecotron) at 30 °C and 100 rpm for a minimum of 72 hours. Sterility of the culture media was assessed visually.

For the PCR-based detection method, larvae were removed from their substrate in a biosafety cabinet using autoclaved forceps and transferred to a pre-weighed 2 mL screw cap tube (Sarstedt, Germany) on ice. Samples were ground with nuclease-free water (400 μL) in the 2 mL tubes with sterile pestles which were cleaned between samples using the following sequence: 5 minutes in 0.6% sodium hypochlorite, rinsing in nuclease-free water and 99% ethanol, and then passing through a flame to remove residual solvent. Homogenates were briefly spun in a benchtop mini-centrifuge and the supernatant was transferred for subsequent analysis. 100 μL were transferred to a glass vial containing 9 mL LB for parallel culture-based detection. 200 μL were transferred to disruptor tubes containing glass beads and 725 μL SLX-Mlus buffer from the E.Z.N.A. Soil DNA Kit (Omega Bio-Tek, USA). DNA was extracted following manufacturer instructions with the following modification: after precipitation with isopropanol, DNA was washed with 70% ethanol, dried in a biosafety cabinet, and resuspended in 50 μL Elution Buffer (E.Z.N.A. Soil Kit). DNA yield and quality were determined using a NanoQuant plate (Tecan Group, Männedorf, Switzerland). PCR was performed by preparing a single master mix containing DreamTaq 10X buffer (Thermo Fisher Scientific, USA), nucleotides, DreamTaq Polymerase, and water, which was then split prior to the addition of each of the following primer sets: universal primers for the bacterial 16S rRNA gene (27F: 5’-AGAGTTTGATCMTGGCTCAG-3’; 1492R: 5’-TACGGYTACCTTGTTACGACTT-3’) and fungal ITS region (ITS1: 5’-TCCGTAGGTGAACCTGCGG-3’; ITS4: 5’ TCCTCCGCTTATTGATATGC-3’), and specific primers for the BSF Elongation Factor 1-alpha (*EF1-a*) gene (Fwd: 5’-AACATGATTACTGGTACGTC-3’; Rev: 5’-AGATAACGTCCAAAGCATC-3’). Reactions of 20 μL were run in parallel using an iCycler thermal cycler (Bio-Rad, USA) with 35 cycles of the following temperature program: 95 °C for 30 seconds, 50 °C for 30 seconds, 72 °C for 2 minutes. To visualize products of all three primer sets in the same gel lane, the resulting PCR products were then pooled by larva and the mixed products were loaded in a 1.5% agarose gel stained with Midori Green Easy (Nippon Genetics Europe, Germany).

For TEM analysis, posterior midguts from six axenic larvae (three early-instar, three late-instar, from two independent rearing cycles) were compared with corresponding samples from six conventionally reared larvae. Posterior midgut was selected because the bacterial load in this gut region is known to be higher compared to other midgut districts in conventional larvae^22^. Samples were collected by dissecting the larvae in sterile PBS, fixed in 4% (v/v) glutaraldehyde in 0.1 M sodium cacodylate buffer (pH 7.4) for 3 hours, and subsequently embedded in Epon-Araldite resin ^19^. Ultra-thin cross-sections (60 nm-thick) of the posterior midgut were obtained with Leica Reichert Ultracut S (Leica, Wetzlar, Germany), stained with lead citrate and uranyl acetate, and then observed with a JEOL JEM-1400Flash transmission electron microscope (Jeol Ltd., Tokyo, Japan) equipped with Morada digital camera (Olympus, Tokyo, Japan). At least 3 different sections were analyzed per posterior midgut sample.

### Substrate comparison (pre-incubation)

A comparison was made between germ-free and conventional rearing of BSF larvae on two substrates: chicken feed and feed-grade wheat bran (Aveve, Belgium). Axenic larvae were first reared on sterile chicken feed for 8 days, reaching an average size of 2 mg, before being transferred to the experimental diets. Six dietary treatments were prepared by moistening chicken feed or wheat bran to their maximum water-holding capacity (Frooninckx et al., 2024). For each substrate, three conditions were tested: (i) conventional: freshly prepared (non-sterile); (ii) axenic: freshly prepared and autoclaved (sterile); and (iii) pre-incubated: prepared, kept 3 days at 27 °C, and then autoclaved (sterile). Each treatment was prepared in triplicate in microbiological glass vials, with 10 larvae and 0.5 g dry-matter substrate per vial. Larvae were maintained at 27 °C and 65% RH for an additional 13 days before sampling (day 21 after egg collection). Axenic status of the sterile treatments was confirmed using culture-based detection and remaining larvae were washed, dried, and individually weighed. One vial from the 3-day pre-incubated chicken feed treatment was determined to have been contaminated and was excluded from the analysis.

### Statistical analysis

For the purpose of visualizing the growth comparison results, smoothed growth curves for conventional, axenic, and substrate-sterilized larvae were estimated using a cubic smoothing spline with four knots (GraphPad Prism 11.0.0). The spline uses a penalization parameter to balance fidelity to the data and smoothness of the curve; this approach is non-parametric and does not assume an underlying growth model or extend beyond the observed data range. Threshold times for 10 and 100 mg were estimated by interpolation along the fitted spline curves.

Statistical analysis was performed in R (version 4.5.1) using RStudio (version 2025.09.1+401). For the endpoint comparison of larval growth on chicken feed and wheat bran substrates (including pre-incubation) a linear mixed-effects analysis was performed using the *lme4* (version 1.1.38)^23^, *lmerTest* (version 3.2.0)^24^, and *emmeans* (version 2.0.1)^25^ R packages. Larval mass on day 21 was analyzed with substrate as a fixed effect and vial as a random intercept to account for the potential non-independence of larvae within the same vial. Models were fitted by REML. Model assumptions were evaluated using residual diagnostics and found to be satisfactory. Random effect variance for vial was estimated to be near zero (singular fit), confirming minimal between-vial variation within replicate treatments. As a result, the model reduced to a fixed-effects model – equivalent to a one-way ANOVA with treatment as the factor. Statistical significance was assessed at α = 0.05, and post-hoc pairwise comparisons used estimated marginal means with Tukey adjustment for multiple testing.

## Results

### Axenic rearing

This protocol was developed at KU Leuven and has been independently reproduced at University of Insubria over multiple rearing cycles spanning more than a year. Axenic larvae reared on sterile chicken feed appear healthy and are capable of pupation and subsequent eclosion; adults have been observed starting 45 days after egg collection compared to 33 days for a typical conventional rearing cycle with the standard genetic line at the Centre of Expertise Sustainable Biomass. By selecting developing egg clutches with visible rudiments of larval antennae, hatch rates of greater than 90% on agar media can be reliably achieved after sterilization. However, presence of emerged first instar larvae in the initial egg mass is the greatest threat to effective sterilization, as microbes that reach the alimentary canal are sheltered from chemical treatment. Optimized timing of egg harvest and careful visual screening of eggs prior to sterilization are therefore important.

### Growth comparison

Across multiple rearing cycles of axenic larvae in 380 mL glass jars, a consistent extended “lag phase” before the appearance of visible growth was observed. Several attempts to quantify this lag in early development were impeded by the difficulty of maintaining sterility during repeated sampling, leading to a change in approach. By decreasing the scale of axenic rearing to 5 g (dry feed), it was possible to achieve sufficient replication of treatments to sacrifice quadruplicate vials at each sampled timepoint. However, attempts to replicate the conventional rearing condition (non-sterile eggs with non-sterile chicken feed) at 5 g scale failed as the substrate was quickly overgrown with mold and no larvae were recovered after 14 days. The converse – axenic condition at conventional rearing scale – was not attempted owing to the difficulty of maintaining sterility in an open container.

The substrate-sterilized condition (non-sterile eggs with sterilized chicken feed), however, proved feasible at both small (5 g dry feed with 15 eggs) and conventional nursery scale (100 g DM feed with 1 g eggs). At nursery scale, no significant difference in average larval size between conventional and substrate-sterilized treatments was observed after 6 days (conventional: 2.6 mg vs. substrate-sterilized: 2.5 mg); this experiment was not continued beyond nursery scale. At 5 g scale, 10/36 substrate-sterilized vials were overgrown with mold and excluded from analysis. Sampling of the remaining replicates, however, revealed a similar growth pattern to axenically-reared larvae reared at the same scale (Figure 2). The growth of larvae in the substrate-sterilized condition thus varied with the rearing scale: resembling that of axenic larvae at 5 g scale but conventional larvae at nursery scale. Conventionally reared larvae followed a typical growth trajectory^26^, with larval mass peaking around 12 days and then decreasing as last instar larvae cease feeding and begin pupation. Axenic and substrate-sterilized larvae grew more slowly but attained a larger size than conventional larvae and did not show any drop in weight or sign of pupation after 21 days, an effect likely explained at least in part by lower larval density and reduced substrate drying in closed containers.

**Figure 2:**
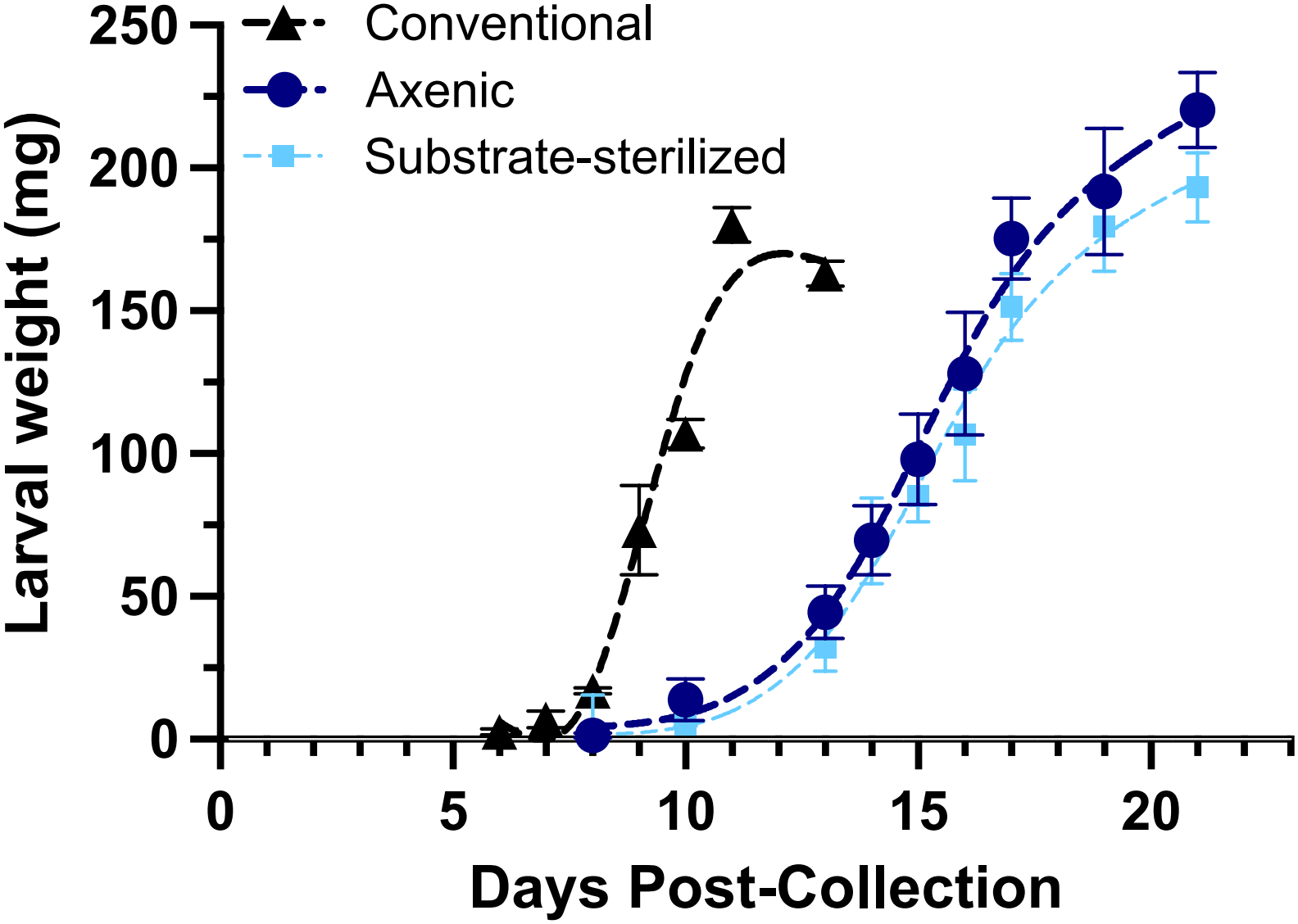
Growth trajectories of axenic, conventional, and substrate-sterilized BSFL reared on chicken feed. Axenic larvae (sterile eggs on autoclaved feed; n=4 vials per timepoint) and substrate-sterilized larvae (non-sterile eggs on autoclaved feed; n=3 vials per timepoint) were reared at 5 g scale in sealed vials that were destructively sampled. Conventional larvae (non-sterile eggs on non-sterile feed) were reared at standard nursery (100 g feed) and rearing (3.3 kg) scale. Conventional sampling ended at day 13 as larvae began transitioning to the prepupal stage. Axenic and substrate-sterilized larvae continued to gain mass through day 21 with no signs of pupation. Points show mean larval mass; error bars indicate ± 95% CI. Lines represent cubic smoothing splines fitted in GraphPad Prism.

Though obtained from different rearing scales, a comparison of the different spline-smoothed growth curves was used to estimate the developmental delay (Table 1). Axenic larvae had a developmental delay of several days when compared to conventionally reared larvae from the same cohort, requiring almost 6 additional days to attain an average size of 100 mg.

**Table 1:** Estimated development time from egg collection to larval mass thresholds.

| Treatment | *Days to 10 mg* | *Days to 100 mg* |
|---|---|---|
| Conventional | 7.7 | 9.5 |
| Axenic | 10.3 | 14.9 |
| Substrate-sterilized | 11.0 | 15.4 |

### Verification of sterility

Successful axenic rearing requires parallel sterilization of two inputs, eggs and substrate, followed by combination of these inputs under sterile conditions. The specific details of the protocol for chemical sterilization of eggs are important^6^ but, if executed correctly, consistent and complete sterilization of eggs has not been an issue in our experience. Likewise for substrate sterilization, a single autoclave cycle has proven to be sufficient for chicken feed and wheat bran; an additional autoclave cycle after 24 hours (i.e., Tyndallization) to ensure removal of recalcitrant microbial spores was tested but did not provide additional benefits for the substrates tested. The most probable route for microbial contamination is through handling error during the combination step or subsequent manipulations; any organism introduced in this manner is likely to be a hardy environmental contaminant (e.g., aero-tolerant (spore-forming) bacteria, environmental fungi) that grows readily on standard rich media. Culture-based screening was therefore used as the primary method of sterility verification (Figure 3A), with PCR performed on a subset of samples to confirm absence of contamination by unculturable microbes (Figure 3B), and TEM imaging of the posterior midgut lumen as a final confirmation of axenic status (Figure 3C).

**Figure 3:**
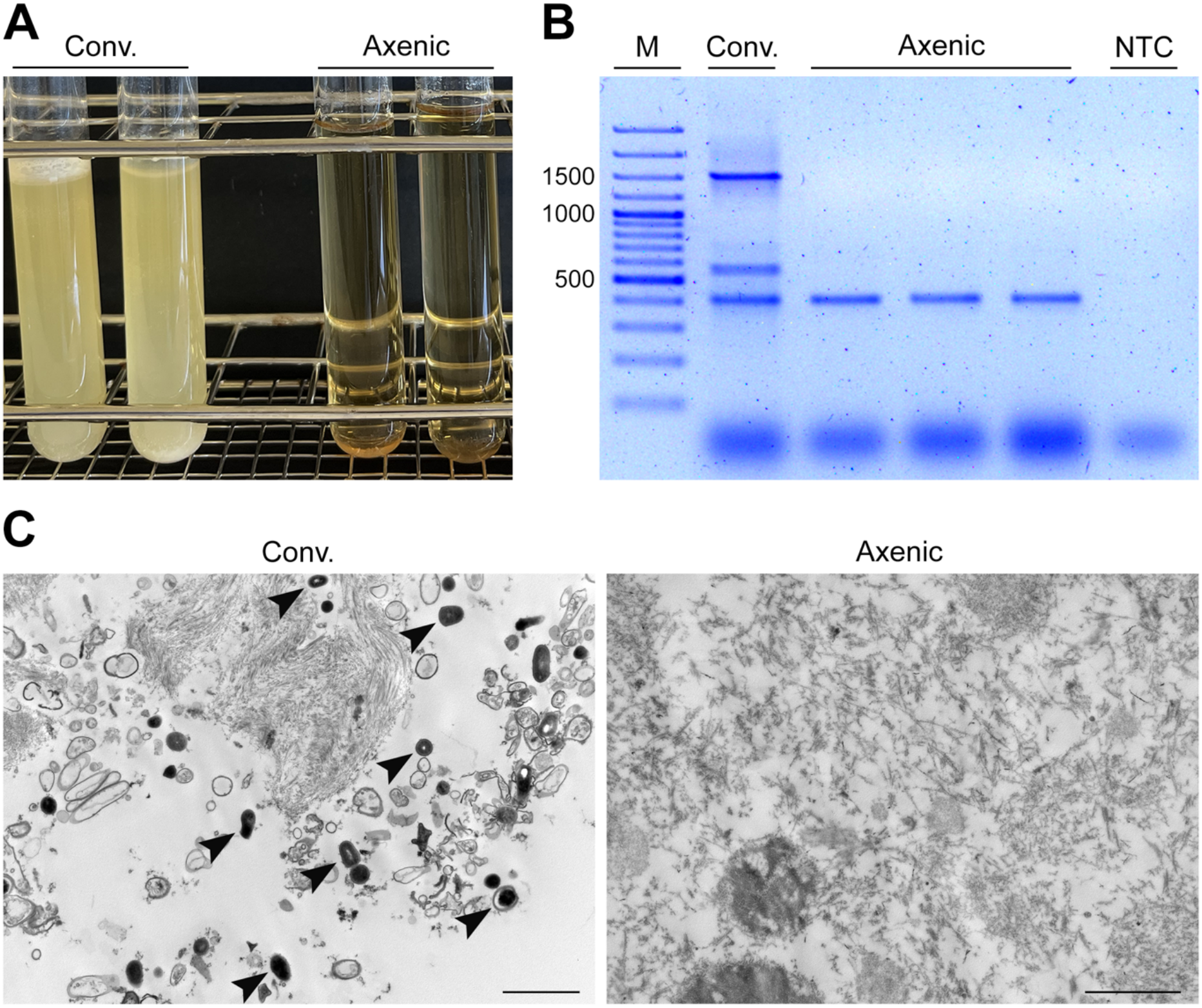
Validation of axenic status of BSFL. Representative images are shown for the three validation tests performed in this study. A) Whole larvae were sampled directly into LB broth and incubated for 72 hours at 30 °C at 100 rpm. Broth containing conventional (conv.) larvae becomes cloudy due to microbial growth while broth containing axenic larvae remains clear. B) PCR using template DNA extracted from either conventional or axenic larvae sampled from three successive rearing cycles, or water (NTC). Primers were designed to target the V1-V9 region of the bacterial 16S rRNA gene (expected product: 1465bp), the fungal ITS region (expected product: ∼500-800bp), or the BSF EF1-α (expected product: 406bp). Selected marker band sizes (bp) are indicated next to lane M. C) TEM images of larval posterior midgut lumen. Arrowheads indicate microbes with visible cell envelopes and internal structure, scale bars correspond to 2 μm.

At each sampling timepoint, single larvae and substrate from axenic vials were inoculated into LB broth. No microbial contamination was detected in any of the axenic vials in the growth trial. In the substrate comparison trial, one preincubated chicken feed vial was determined by broth culture turbidity to have been contaminated and was excluded from the analysis.

DNA extracted from three independent production cycles of axenic larvae yielded no amplification with 16S or ITS primers, while the EF-1α positive control confirmed successful extraction of amplifiable template from the same samples (Figure 3B). DNA extracted from conventional larvae produced strong 16S and ITS amplification as expected.

TEM examination of posterior midgut revealed no microorganisms in the gut lumen. By contrast, comparable sections from conventionally reared larvae showed abundant membrane-enveloped cells consistent with bacteria throughout the midgut lumen (Figure 3C). The contrast was unambiguous across all sections examined.

Taken together, these results indicate that culture-based verification is generally sufficient for routine confirmation of axenic status in this system. PCR and TEM corroborated the culture results without revealing any additional microbial presence, supporting the use of standard aerobic culture as the primary and most practical screening method for laboratories adopting this protocol.

### Substrate comparison (pre-incubation)

To confirm that the functional contribution of the microbiome is substrate-dependent, a comparison was undertaken of axenic and conventional larvae reared on chicken feed and wheat bran, with an additional pre-incubation treatment prior to sterilization to investigate the nature of microbe-mediated effects (Figure 4). Axenic larvae reared on wheat bran without pre-incubation were significantly smaller at day 21 than all other treatment groups (p < 0.002); no significant differences between any other groups were detected. Pre-incubation of wheat bran with its endogenous microbial community prior to sterilization restored axenic larval growth to levels indistinguishable from conventional rearing. Sterilization of chicken feed, with or without a pre-incubation step, had no significant effect on axenic larval growth, consistent with the prior observation that axenic larvae grew well on autoclaved chicken feed.

**Figure 4:**
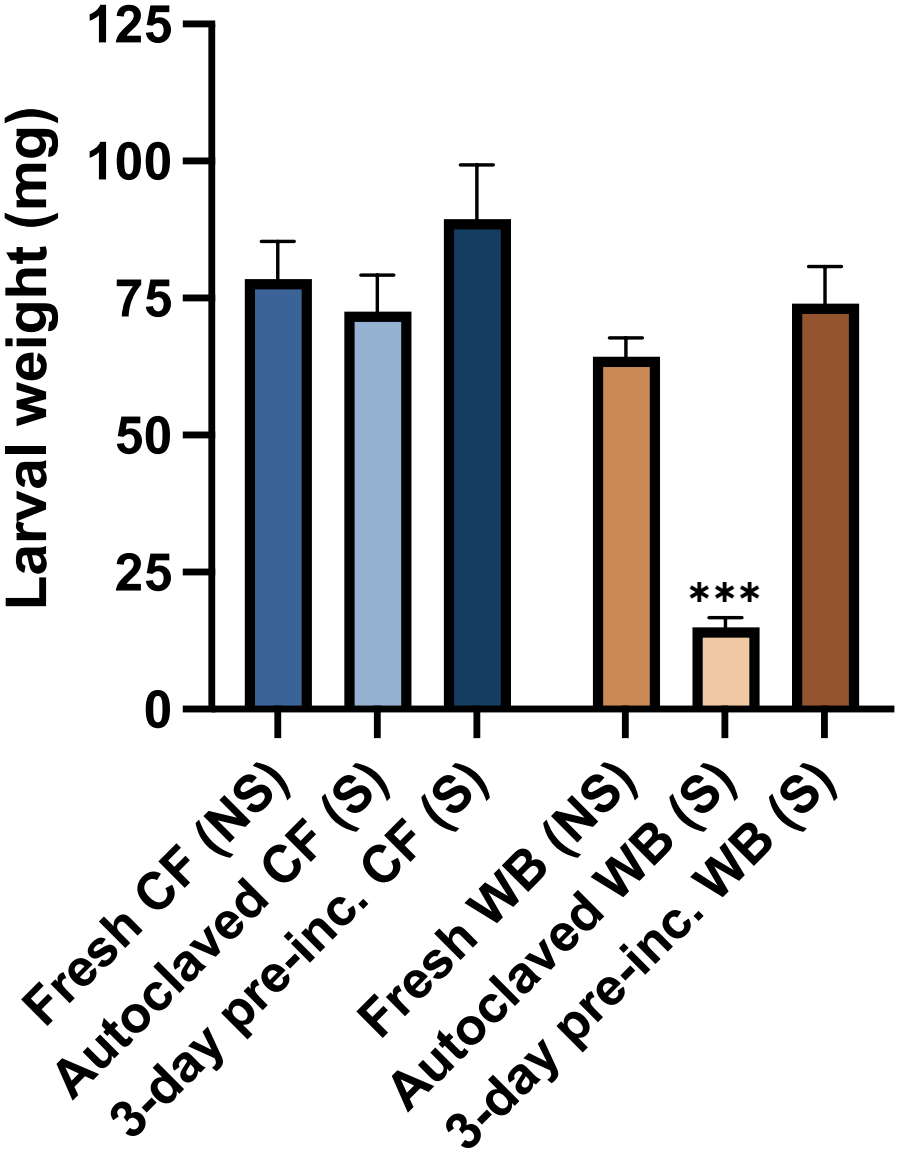
Comparison of microbial contribution to larval growth in chicken feed and wheat bran. Axenic larvae were reared on sterile CF for 8 days before transfer to one of six diets: freshly prepared (non-sterile), freshly prepared and autoclaved (sterile), or pre-incubated for 3 days at 27 °C prior to autoclaving (sterile), applied to both CF and WB substrates. Bars show the mean final mass (21 days after egg harvest) of individual larvae ± SEM. No significant differences were observed between chicken feed substrates. Fresh-made sterile WB resulted in significantly reduced growth relative to all other treatments (p < 0.001), while pre-incubation prior to sterilization rescued larval performance.

## Discussion

An important contribution of this study is a reproducible method for generating axenic BSFL that are developmentally competent through to adult eclosion, validated over multiple rearing cycles across two independent laboratories. The accompanying open-access protocol yields larvae demonstrably germ-free by culture, PCR, and TEM. The absence of 16S rRNA gene amplification in axenic BSFL DNA samples is also notable because it confirms that the genetic line used in this study does not harbor obligate bacterial endosymbionts – a point that, to our knowledge, has not previously been explicitly addressed in BSF. The presence of endosymbionts (e.g., *Wolbachia*) in *Drosophila*, however, varies between lineages^27^ so this should be treated as a single datapoint rather than conclusive evidence. The use of TEM to visualize the microbe-free larval gut lumen provides a novel amplification-independent confirmation of germ-free status, beyond what has been previously reported in other axenic insect models.

Previous longitudinal studies of axenic BSFL reported minimal growth under germ-free conditions^9,28^ while studies demonstrating robust axenic growth have relied on comparisons at a single time point^11,12^, making this the first study to characterize the full growth trajectory of axenic BSFL that achieve developmental competence. The growth curve is revealing: if comparisons are made at a single time point, a developmental delay of a few days can result in a 100-fold discrepancy in larval mass depending on the moment of observation. Time-to-weight or time-to-development thresholds (e.g., pupation) may therefore provide useful additional context in axenic studies where full longitudinal sampling is not practical. The mechanism(s) underlying the delayed development of axenic BSFL on chicken feed are not yet clear, but the continuous growth data constrain the possibilities. The delay is not a fixed lag followed by normal growth: threshold time analysis shows it widening from approximately 2.6 additional days to reach 10 mg to 5.4 additional days to 100 mg (Table 1), indicating that axenic larvae grow more slowly through mid-development, not merely start late. Nevertheless, axenic larvae reared on chicken feed can ultimately attain large size, pupate, and eclose, suggesting that chicken feed does not lack any essential nutrient in absolute terms. The larger final size of axenic larvae in this study is likely an artifact of lower larval density rather than a genuine growth advantage; however, it is consistent with the interpretation that the developmental delay reflects reduced efficiency of nutrient assimilation in the absence of microbial activity, rather than a strict nutritional deficiency. This is in contrast to axenic larvae reared on sterile wheat bran, where larval development remained significantly impaired even after 40 days (data not shown).

The substrate-sterilized condition, in which non-sterile eggs were reared on autoclaved chicken feed, offers additional insight into the nature of the developmental delay. At conventional nursery rearing scale (100 g DM feed), substrate-sterilized larvae were indistinguishable from conventional larvae after six days, indicating that autoclaved chicken feed is not growth-limiting when rearing is conducted at standard colony density. At vial scale, however, substrate-sterilized larvae (which carry their native microbiota) grew indistinguishably from axenic larvae. The developmental delay at vial scale is therefore not specific to the axenic condition, as larvae with an intact egg microbiome showed the same impairment when reared at small scale on sterile substrate. It is possible that the egg-associated microbiome is simply poorly suited to facilitating optimal larval growth: Klammsteiner *et al.* found strong divergence between the BSF egg and larval microbial communities^29^. However, this pattern is also consistent with previous observations of scale-dependent effects^26,30–32^, and raises the intriguing question of whether the developmental delay is at least partially a scale artifact rather than an intrinsic consequence of axenic status. Definitive evidence on this front would require rearing axenic larvae at conventional scale or rearing conventional larvae at axenic scale. The failure of the conventional treatment at vial scale in this study, where non-sterile substrate was rapidly overgrown with mold rather than supporting larval growth, is thus unfortunate.

Finally, the chemical sterilization procedure used to generate axenic eggs may itself impose a developmental burden independent of microbial status. Bleach and ethanol exposure, while necessary to eliminate surface-associated microbes, could affect egg viability or delay hatching, potentially contributing to the observed developmental delay^33^. Disentangling this effect from the absence of microbes would require a source of germ-free eggs devoid of any chemical treatment – for example, by breeding germ-free adults to produce axenic offspring. This approach has been achieved in other insect models^34^ but is considerably more technically demanding for BSF than the larval rearing protocol described here, as it requires maintaining sterile adult housing, mating, and oviposition environments. Whether axenic adults produced using this protocol are reproductively competent remains to be determined: the environmental conditions required for BSF mating (high-intensity light and warm, moist ambient conditions with space to fly) are challenging to provide in a closed sterile system. These limitations notwithstanding, the method described here provides a reproducible and accessible platform for investigating host-microbiome interactions in BSFL.

Several previous studies have contributed to the development of viable axenic/gnotobiotic rearing methods for BSFL^6–11^. This literature is somewhat fragmented, but a recurring theme is that generating germ-free larvae is relatively straightforward but ensuring that the sterile substrate can support complete larval development is not. The results of this study reinforce this conclusion. Axenic larvae reared on autoclaved chicken feed exhibited a mild developmental delay when compared to conventional rearing, while axenic larvae on autoclaved wheat bran were more severely impaired, even though chicken feed and wheat bran perform similarly under conventional rearing conditions. The growth impairment in wheat bran could be rescued by pre-incubation of the substrate with its endogenous microbial community prior to sterilization, indicating that, at least for wheat bran, the critical microbial contribution to BSFL growth is a lasting modification of the substrate rather than an ongoing interaction with living microbes. There is a parallel in this observation to recent work in the field of soil ecology, where the microbial legacy of soils is gaining recognition as a hidden driver of plant performance^35,36^.

The finding that the key microbial contribution to BSFL development in wheat bran is environmental and substrate-borne has further implications for the reproducibility of axenic rearing studies in general. Feed-grade commercial substrates such as wheat bran are not sterile, and quality standards and safety regulations typically utilize CFU-based metrics, which only account for viable (i.e., living) microbial biomass. Thus, microbial history is typically an uncontrolled, unreported, and largely unknowable variable: some microbial metabolites and modifications of the substrate survive sterilization, meaning that two batches of nominally identical feed ingredients could yield different outcomes in axenic rearing trials depending on the extent of prior microbial colonization. This may partly account for the fact that some previous studies report axenic rearing on wheat bran substrates^8,10^, and it suggests that feed ingredients below laboratory grade that are intended for formulation of axenic diets may require further scrutiny. The pre-incubation approach originally described by Greenberg (1954)^16^ and adapted in this study has proven to be a practical rescue strategy for axenic rearing of fly larvae, though it should also not be assumed that all substrates contain equally well-suited endogenous microbial communities or that all pre-incubated substrates are nutritionally equivalent. Finally, future studies should consider the (potentially unknown) impact of microbial pre-conditioning in sterilized substrates when constructing nutritional models of the BSF-microbe-substrate system.

The pre-incubation result demonstrates that this system can be used not only to remove microbes but to explore their functional contributions to BSFL development. Visual inspection of the pre-incubated wheat bran vials prior to sterilization revealed that the dominant microbial taxa varied between replicates, with three primary phenotypes observed: “brown” (no visible change), “red” (a color change of the wheat bran), and “fuzzy” (visible mold growth above and within the substrate). Contrary to expectation, no differences in larval growth were observed between these phenotypes after sterilization, suggesting that while microbial functions are critical for BSFL development in wheat bran, the functions in question may not be unique to specific taxa or communities. This finding aligns with growing calls to move beyond compositional profiling toward functional characterization of microbiome contributions^4,37^ and demonstrates that axenic rearing systems are powerful tools for differentiating between taxonomic and functional diversity.

## Acknowledgements

Scientific support from CRIETT center of University of Insubria (instrument codes code MIC01 and MIC06) is greatly acknowledged. This research was supported by the FWO (Research Foundation Flanders) under grant agreement S008519N (ENTOBIOTA) and a travel grant (K223625N), as well as by a KU Leuven Start-Up grant (STG/24/004) and the Francqui Foundation Start-up grant of Prof. Jeroen De Smet. The funding agencies played no role in study design, data collection, analysis and interpretation of data, or the writing of this manuscript.

## CRediT author contribution summary

NAS, JDS, GT, and DB conceived the experiments. NAS, JA, and DB developed the methodology, NAS, DB, JA, and MM performed the experiments. NAS and DB visualized the results and performed the formal analysis. NAS drafted the original manuscript, all authors read and approved the final manuscript.

